# Forecast stacking of a behavioural model ensemble selects transmission-reducing mechanisms across time and space during the COVID-19 pandemic

**DOI:** 10.64898/2026.12.18.775213

**Authors:** Tim Van Wesemael, Tijs W. Alleman, Luis E. C. Rocha, Jan M. Baetens

**Affiliations:** BionamiX, Department of Data Analysis and Mathematical Modelling, Ghent University, Ghent, Belgium; Department of Public and Ecosystem Health, College of Veterinary Medicine, Cornell University, Ithaca, New York, United States of America; Department of Economics, Ghent University, Ghent, Belgium; Department of Physics and Astronomy, Ghent University, Ghent, Belgium

## Abstract

Human behaviour influences epidemics, but the behavioural mechanism that results in the forecasts with lowest errors is unknown and may change over time. We therefore build a forecast ensemble consisting of a compartmental epidemic model with a fixed transmission rate and eight extensions that differ only in their behavioural mechanism. Each ensemble member is fitted independently to hospital occupancy, with the same clinical parameters in all considered countries. Each member forecast for the hospital occupancy is then rescaled to the most recent observation and combined into one forecast by ensemble combination weights that minimise the forecast error on held-out days before each forecast. Applied to twelve countries and two forecast horizons during the 2020 COVID-19 pandemic, the ensemble combination has a lower forecast error (weighted interval score) than a naive baseline in 22 out of 24 forecast tasks. The compartmental model without behavioural mechanism has a higher error than the naive baseline in all 24. Forecasts combined under optimised weights yield a lower error than uniform weights in all but one forecast task. Shapley shares attribute the improvement over the compartmental model with a fixed transmission rate among the behavioural members and indicate which behavioural mechanisms describe the observed hospital occupancy. On average, no member receives more than about a fifth of the improvement in any epidemic phase. Behavioural members driven by external data have the largest shares while hospital occupancy increases. In the later phases, behavioural mechanisms with weakening adherence have the largest shares. This ensemble combination framework of simple behavioural mechanisms can be easily applied to other countries and epidemics to indicate which behavioural mechanisms a more detailed model should reproduce.

**Author summary:** Making reliable hospital occupancy forecasts during a pandemic requires making assumptions on how the population will react. In this work, we defined nine mathematical models that share one clinical description of disease transmission and differ only in how people reduce their contacts. Some use external data, such as mobility patterns, while others react endogenously to hospital occupancy or include weakening adherence over time. We applied this modular set-up for COVID-19 hospital occupancy to twelve countries in 2020. Because the models differ only in behaviour, how much each one improves the forecast indicates which behavioural responses are consistent with the observed occupancy. We found that no single response dominates. However, models that use external data improve forecasts the most while hospital occupancy increases. From the epidemic’s peak, models in which people react to hospital occupancy with weakening adherence work best. These results can tell modellers which behavioural mechanisms a more detailed model should include.

## Introduction

The COVID-19 pandemic highlighted the importance of reliable epidemic severity forecasts for planning healthcare resources and guiding policy interventions [1, 2]. Producing such forecasts was difficult. Host populations responded to the pandemic, out of rational or irrational fear, under peer pressure, or following governmental interventions [3–6]. These behavioural responses feed back on transmission, a key challenge of epidemic modelling [7]. Which mechanism drives the behavioural response is far from settled, yet the choice of mechanism influences forecast accuracy [8, 9]. Many models have been proposed to capture the behavioural response [6, 10]. A purely *phenomenological* option fits a curve directly to the time-varying transmission reduction, without committing to a data source or causal mechanism. Where a mechanism is assumed instead, models split into *exogenous* and *endogenous* classes [11]. The *exogenous* class uses external data, such as mobility [12], indicators of governmental interventions [13], or surveys [14]. Used correctly, such models can enhance understanding of transmission mechanisms, but unless the data themselves can be reliably extrapolated, their value for forecasting is limited. The *endogenous* class instead encodes the complete feedback loop mathematically, but requires extra assumptions that, if well constructed, can still yield reliable forecasts [8, 15]. These assumptions range from simple population-level inhibitory feedback [16] through coupled disease–awareness dynamics on social networks [17] to detailed game-theoretic models [18].

Reliable data are essential for *exogenous* models and can strengthen *endogenous* ones [19]. The data range from mobility patterns and surveys on contact reduction [20, 21] to proxies such as media coverage [22] and social media posts about mitigation measures [23–26]. More data by themselves, however, do not settle which behavioural mechanism is most trustworthy. Data-driven models are regularly matched by *endogenous* ones, because the limitations of the data they rely on offset their extra information [8]. Each model class and data source has its own strengths and limitations, and relative skill depends on geographical context and scoring method [8]. In a 14-country survey, adherence to protective behaviours changed with cost, habit and trust [27]. These factors differ between countries and drift over the course of an epidemic, so the behavioural mechanism that best describes the data can change with the epidemic phase and the country [9, 28].

One option is to combine several mechanisms into a single model [15]. An alternative is to define a set of smaller, individually interpretable models and combine their forecasts into an ensemble. Such ensemble methods are well established in weather and climate forecasting [29], and have been studied for influenza [30, 31], dengue [32–34] and COVID-19 [35]. During the pandemic, ensemble forecast hubs also played an important role, aggregating the forecasts of many research groups [36–38]. These hubs benefited from the diversity of dozens of independently constructed members. Even so, they rarely anticipated a change in trend [38–40]. In epidemic forecasting, member-specific weights learned from past skill have rarely improved on a uniform combination [34, 41, 42]. Dynamically learned weights are noisy, and that noise can outweigh the bias of uniform weights unless the optimal weights are distributed far from uniform [32, 43, 44]. If different members stand out in different epidemic phases, the optimal weights concentrate on members that capture the current phase well, and may change over time.

Much of the methodology for weighting forecasts comes from outside epidemiology. The Shapley value from cooperative game theory has been used in econometrics and actuarial science to derive combination weights from each model’s contribution to the combined forecast [45, 46]. The Shapley value a model receives measures how much that model matters to a multi-model ensemble [47]. Optimised combination weights tend to concentrate on one of several members with similar forecasts, whereas the Shapley value quantifies the forecast skill each member adds.

Detailed behavioural models are crafted for specific countries [48, 49]. In this work, we aim for a framework that forecasts COVID-19 hospital occupancy with behavioural models in many countries without country-specific respecification, and that indicates which behavioural mechanisms describe the data in each epidemic phase. We introduce the Behavioural Model Ensemble (BME), which consists of nine members. These are a compartmental Susceptible-Infective-Recovered model with prehospital and hospitalised compartments (SIR model) and eight behavioural extensions of it. The clinical parameters of the epidemiological transmission model and all priors for the Bayesian inference are the same in every country, and only the basic reproduction number and the behavioural parameters of each ensemble member are inferred. Every member forecast is anchored, i.e. rescaled to the latest observation, so the member forecasts differ only in their shape. Among the models of the US COVID-19 Forecast Hub, those that capture the transmission process, project behavioural reactions and reset their state to the observed data in this way make more accurate long-term forecasts of deaths [50]. Because the members share their transmission model, the BME gives up the diversity of a forecast hub in exchange for the ability to attribute forecast skill to behavioural mechanisms.

Each forecast starts on a forecast origin and uses only earlier observations. The weighted interval score (WIS) measures the error of a forecast, so a lower WIS means higher forecast skill. At each origin, we assign one learned weight per member by minimising the WIS of the combined predictive distribution over a held-out window preceding the origin. We call this approach, inspired by Bayesian model stacking [51], scale-anchored WIS stacking. We then attribute the improvement over the SIR model to the behavioural members with Shapley values. We do so under the learned weights and under hindsight weights, which give the lowest WIS on the days being forecast and are therefore known only afterwards. The attribution under hindsight weights therefore indicates which behavioural mechanisms describe the data in each epidemic phase. We test the BME on COVID-19 hospital occupancy in twelve countries, focussing on Belgium, Sweden and Peru. With the same clinical parameters and priors in every country, the BME forecasts better than a naive baseline in nearly all combinations of country and forecast horizon (14 and 28 days), whereas the anchored SIR model never does. Scale-anchored WIS stacking improves on uniform weights in nearly all of them. Under hindsight weights, the behavioural member with the largest Shapley share differs between epidemic phases.

## Results

### In-sample fits for Belgium

We first fit the nine members (Table 1) of the BME to Belgian hospital occupancy data up to 31 December 2020 (Fig 1). The fit is scored by its WIS, which is lower for closer fits. The behavioural members are combined without anchoring, with uniform weights or with in-sample WIS stacking, which optimises the weights on the fitted data (see Materials and methods).

**Fig 1.**
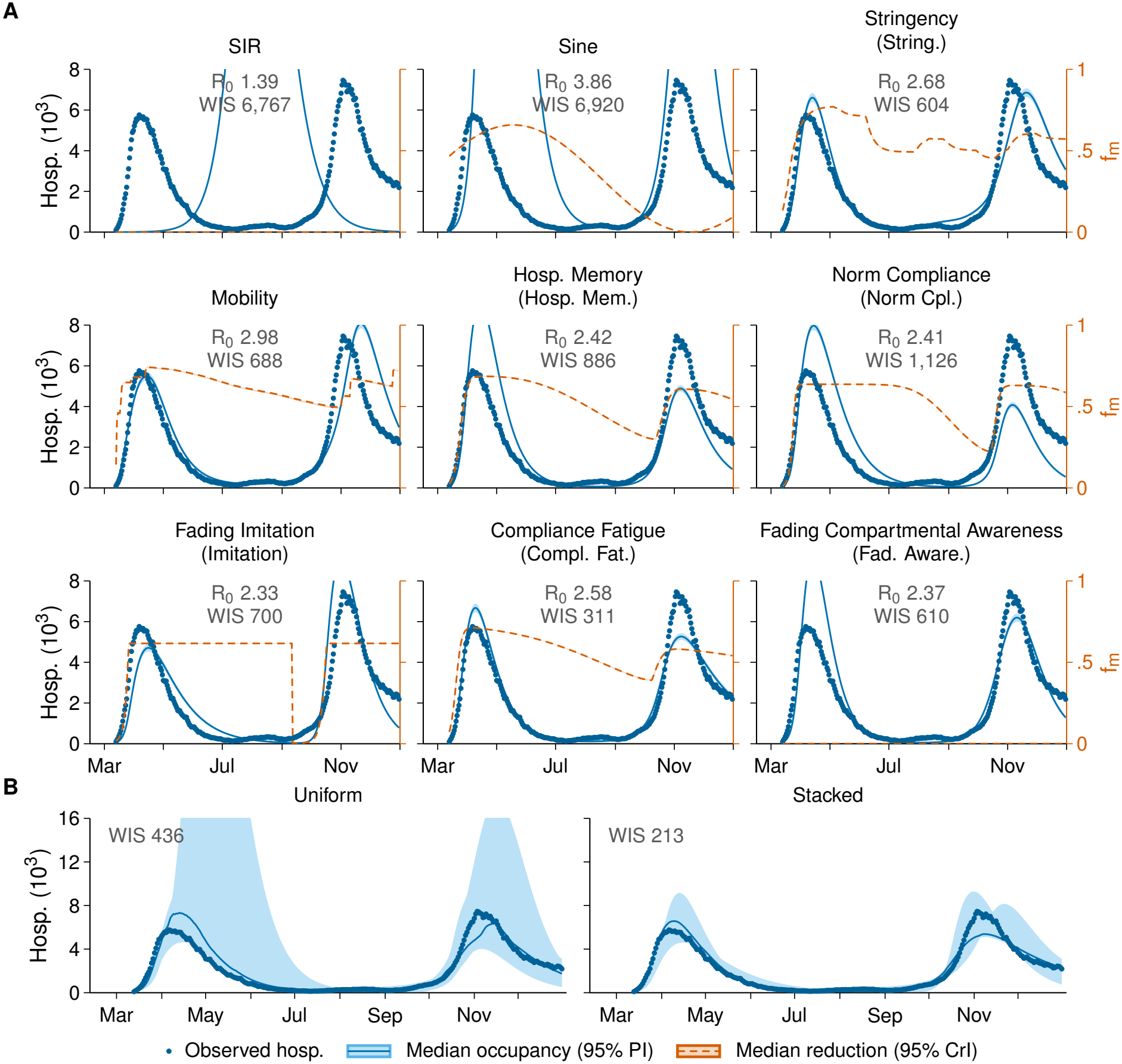
In-sample fits for Belgium. (A) The nine members, each fitted independently to Belgian COVID-19 hospital occupancy data until 31 December 2020. The median and 95% prediction interval of the posterior predictive occupancy are shown on the left axis, and the median and 95% credible interval (CrI) of the behavioural reduction *f*_m_ on the right axis, along with the in-sample WIS and the posterior median of *R*_0_. (B) The behavioural members, combined with uniform weights (left) and with in-sample WIS stacking (right).

**Table 1.** Behavioural members. Class, driver, extra states and free parameters of the behavioural members. Symbols are defined in Materials and methods.

| *m* | Member | Class | Driver | Extra states | Free parameters |
|---|---|---|---|---|---|
| 0 | SIR model | – | – | – | *R*<sub>0</sub> |
| 1 | Sine | *phenomenological* | – | – | *R*<sub>0</sub>, *p*, *q* |
| 2 | Stringency | *exogenous* | stringency | *z* | *R*<sub>0</sub>, *A*, *ψ*, *τ*<sub>↑</sub>, *τ*<sub>↓</sub> |
| 3 | Mobility | *exogenous* | mobility | *z* | *R*<sub>0</sub>, *A*, *ψ*, *τ*<sub>↑</sub>, *τ*<sub>↓</sub> |
| 4 | Hospitalisation Memory | *endogenous* | *H* | *z* | *R*<sub>0</sub>, *A*, *σ*, *τ*<sub>↓</sub> |
| 5 | Norm Compliance | *endogenous* | *H* | *z* | *R*<sub>0</sub>, *A*, *z*<sub>*c*</sub>, *τ*<sub>↓</sub> |
| 6 | Compliance Fatigue | *endogenous* | *H* | *z*, *x* | *R*<sub>0</sub>, *A*, *σ*, *τ*<sub>↓</sub>, *r*<sub>*F*</sub> |
| 7 | Fading Imitation | *endogenous* | *H* | *z* | *R*<sub>0</sub>, *A*, *η*, *χ*, *μ* |
| 8 | Fading Compartmental Awareness | *endogenous* | *H* | *S*<sub>a</sub> | *R*<sub>0</sub>, *A*, *γ*, *μ* |

The SIR model and Sine have the highest WIS, 6,767 and 6,920. Without waning or a behavioural response, the SIR model leads to a single hospital occupancy maximum, which it fits to the early increase only. Its median reaches a maximum hospital occupancy between the two observed maxima, 3.2 times the observed maximum. Sine adds seasonality, which allows for more than one maximum, but its median reaches 5.1 times the observed maximum. The other seven behavioural members have a WIS between 311 and 1,126. Compliance Fatigue has the lowest, followed by the *exogenous* Stringency and the *endogenous* Fading Compartmental Awareness (604 and 610), and Norm Compliance has the highest of the seven.

Compliance Fatigue, Norm Compliance and Hospitalisation Memory fit similar behavioural reductions *f*_m_ (Fig 1A). Their medians reach a maximum in April, a minimum in October and then increase again. The observations constrain *f*_m_ only through the hospital occupancy, so members with different mechanisms can fit the same curve in sample. The forecasts of these members can extrapolate differently, and the differences vary between countries.

The inferred *R*_0_ depends on the mechanism underlying the member (Fig 1A). The SIR model has the lowest posterior median, 1.39, and the medians of the seven *exogenous* and *endogenous* members lie between 2.33 and 2.98. Sine has the highest *R*_0_, 3.86, because its reduction is already 0.47 on the first day of the fitted data.

The uniform combination of the eight behavioural members has a WIS of 436, lower than that of every member except Compliance Fatigue (Fig 1B). Stacking lowers the WIS even more, to 213. The medians of both combinations exceed the first observed maximum and stay below the second.

In sample, the 95% prediction intervals of every member are too narrow, which is possible under misspecification [52]. The discrepancy between members improves the coverage of the combinations, the fraction of observations within the prediction interval. In the uniform combination 91% of the observations lie within the 95% prediction interval, and in the stacked combination 89%, with intervals over four times as narrow.

### Rolling-origin forecasts for Belgium

We evaluate the BME out of sample at rolling forecast origins *T*_i_, 14 days apart in 2020. At each origin, the nine members are fitted on a training window, which is followed by the weight window, the last *W* = 5 days before the origin. The learned weights ***w***_i_ are optimised on the weight window. The resulting combined forecast, the BME forecast, is scored on the score window, the *L* days from the origin onwards (Fig 2). The forecast horizon *L* is 14 or 28 days, and 14 days unless stated otherwise. The relative WIS (rWIS) divides the WIS of a forecast by that of the naive baseline, whose median repeats the last observation, so an rWIS below one means a lower WIS than that of the naive baseline. The Shapley value of a behavioural member is the improvement in log-WIS from adding it, averaged over all orders in which the behavioural members can be added to the SIR model. Its Shapley share *s*_i,m_ is this value divided by the sum of the absolute values of all behavioural members, and the leader 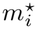 of an origin has the largest share.

**Fig 2.**
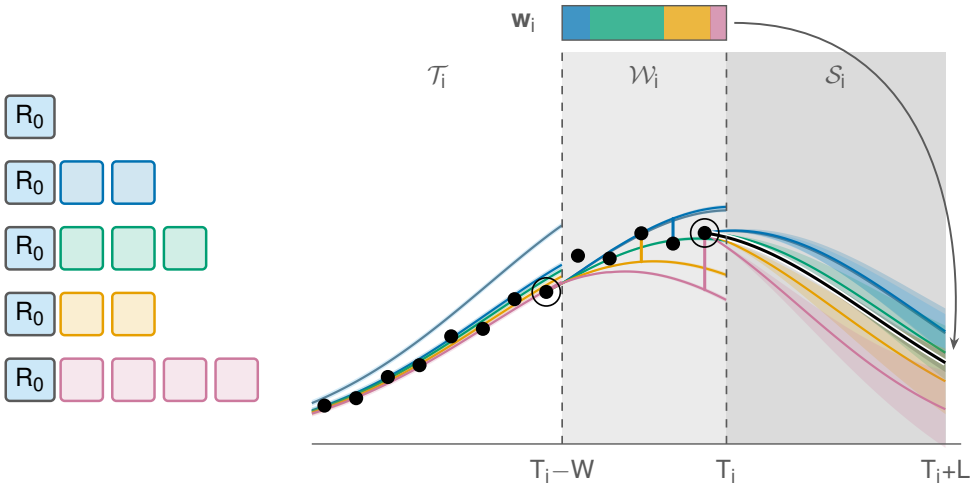
Forecast stacking schematic. All members are fitted to the same observations (black dots) on the training window 𝒯_i_, which ends before *T*_i_ − *W*. In each window, every member trajectory and its band are anchored (Eq (22)) to the last observation before that window (circled). The learned weights ***w***_i_ minimise the WIS over the weight window 𝒲_i_ and give the combined forecast (black) over the score window 𝒮_i_.

On Belgian hospital occupancy data, the BME has an rWIS below one at 17 of the 20 origins and a geometric-mean 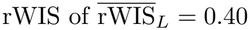. Fig 3B shows the learned weights and Fig 3C the Shapley shares.

**Fig 3.**
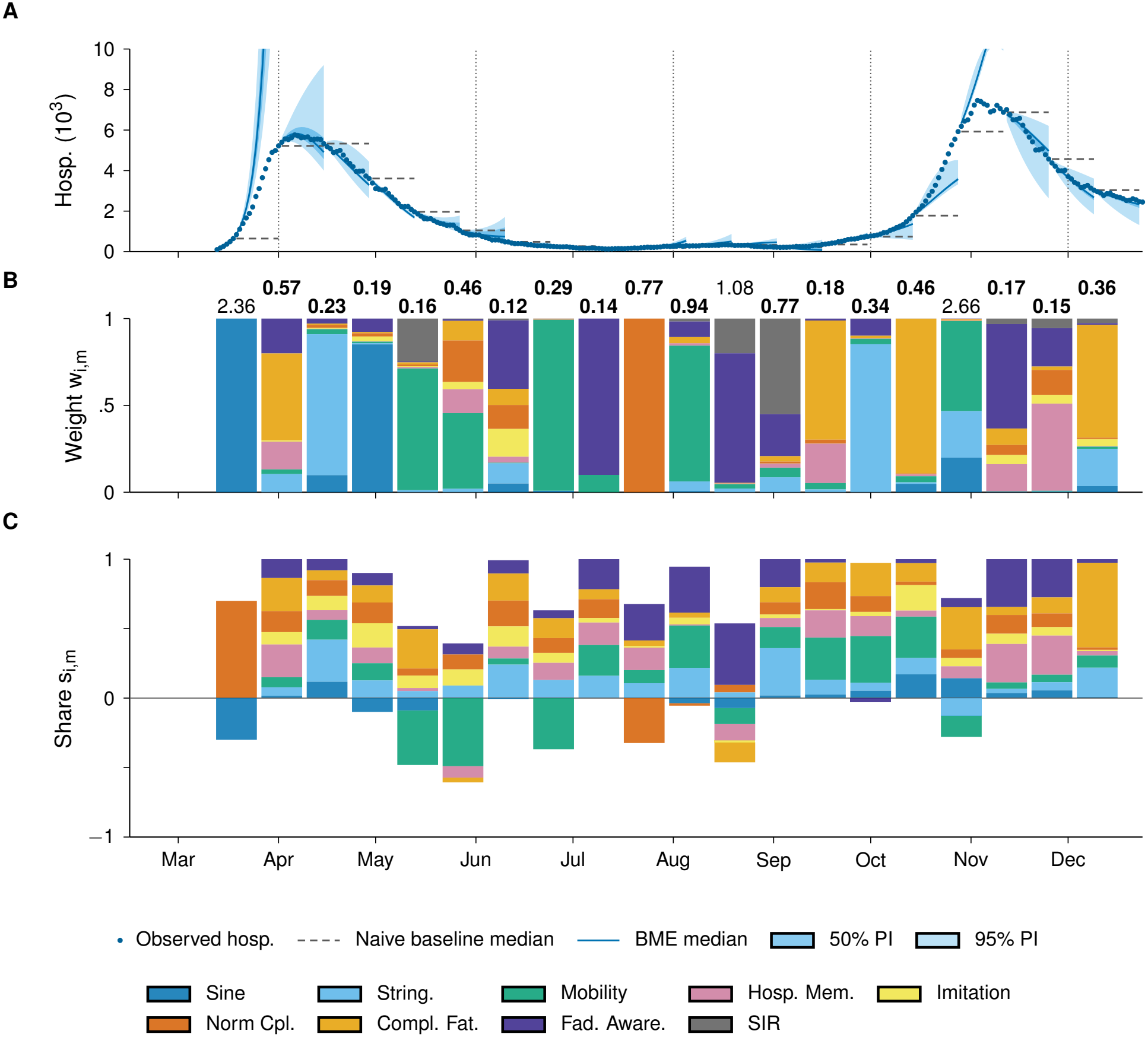
Rolling-origin forecast of Belgium. (A) 14-day forecasts at rolling origins: BME median with 50% and 95% prediction intervals (PIs), observed hospital occupancy (dots), and naive baseline median (dashed). (B) Learned weights ***w***_i_ at each origin. Above each bar is that origin’s rWIS, bold where it is below one. (C) Shapley share *s*_i,m_ of each behavioural member at each origin.

The BME forecasts the first maximum hospital occupancy, but not the second one. The second origin, 2 April, occurs six days prior to the maximum on 8 April. The median reaches its maximum on the observed day, and the 50% prediction interval contains the height of the maximum. During the decreasing phase that follows, the rWIS is below one at all four origins from 16 April to 28 May.

From 11 June to 3 September, hospital occupancy is low and nearly constant. The rWIS of the BME is below one at all origins in that period except on 20 August (1.08). The member with the largest weight changes at each of the 6 steps between them. When occupancy is stable, the member forecasts nearly coincide on the weight window, so the stacking objective of Eq (23) has a weakly identified minimum and a weight of one is weak evidence for that member. The rWIS of the BME reaches its highest value of the year, 2.66, at the origin of 29 October, seven days before the second maximum in hospital occupancy on 5 November. The 95% prediction interval does not contain the maximum occupancy.

The prediction intervals are too narrow. In the score windows of the 15 and 29 October origins, the 50% prediction intervals contain none of the 14 observations. At 17 of the 20 origins a single member has a weight above one half, but the member differs between origins. All behavioural members except Sine are the leader 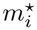 at at least one origin. The ranking of the members by Shapley share changes over origins, often differing from their rank by in-sample WIS (Fig 1). Mobility has the largest weight most often, at 5 origins, followed by Compliance Fatigue and Fading Compartmental Awareness at 4 origins each. At 7 of the 19 origins at which a behavioural member has the largest weight, that member has a negative Shapley share, and at 4 of these it is Mobility. A large learned weight thus reflects the weight window and does not show that the member improves the forecast on the score window.

### Rolling-origin forecasts for Sweden and Peru

We repeat the forecast experiment for Sweden and Peru over the same period (Figs 4 and 5). Sweden relied on voluntary measures rather than a lockdown [49]. Peru had a single maximum hospital occupancy of 14,181 patients on 17 August. The geometric-mean rWIS is 0.62 in Sweden and 0.50 in Peru (Table 2).

**Fig 4.**
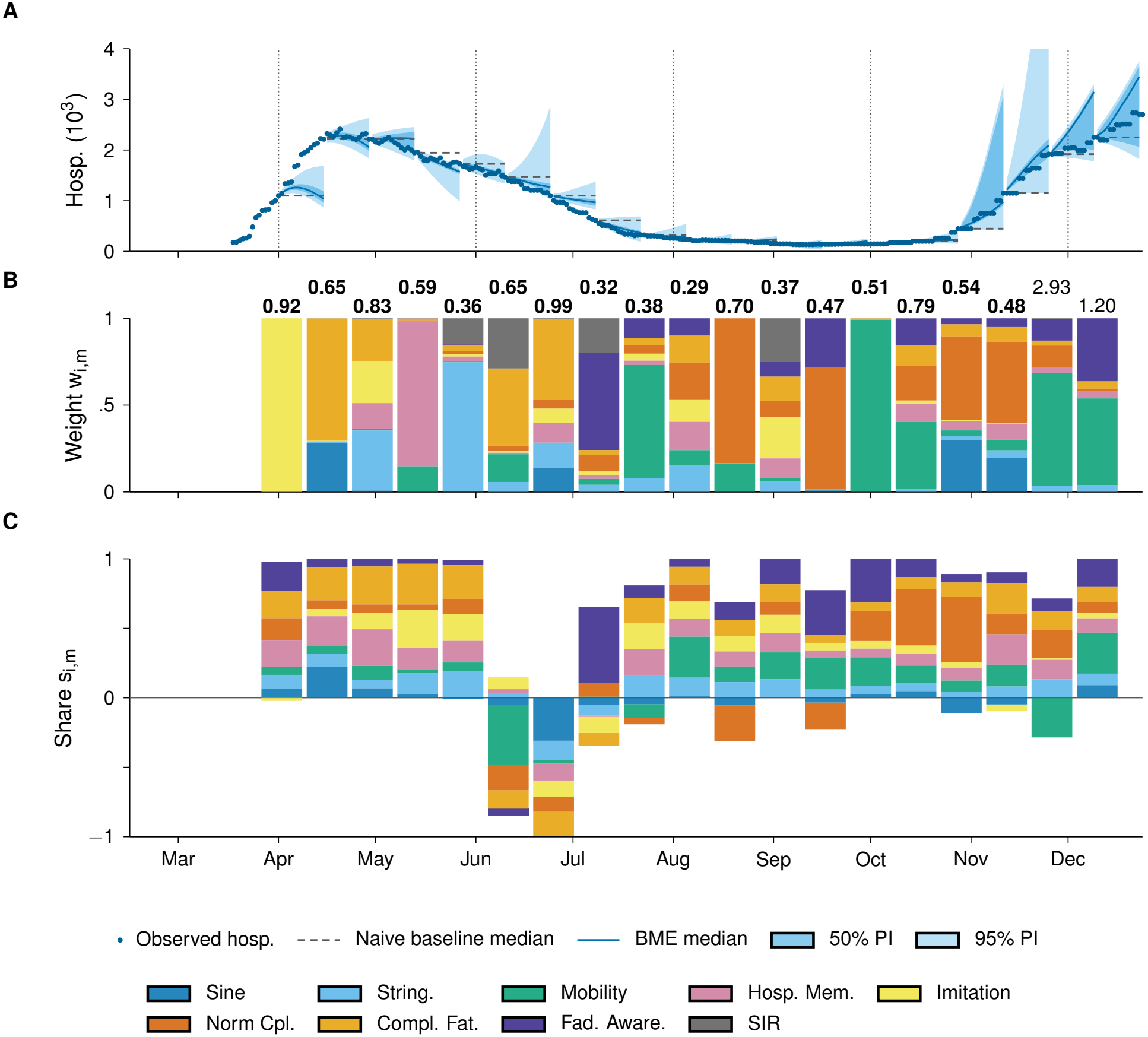
Rolling-origin forecast of Sweden. (A) 14-day forecasts at rolling origins: BME median with 50% and 95% PIs, observed hospital occupancy (dots), and naive baseline median (dashed). (B) Learned weights ***w***_i_ at each origin. Above each bar is that origin’s rWIS, bold where it is below one. (C) Shapley share *s*_i,m_ of each behavioural member at each origin.

**Fig 5.**
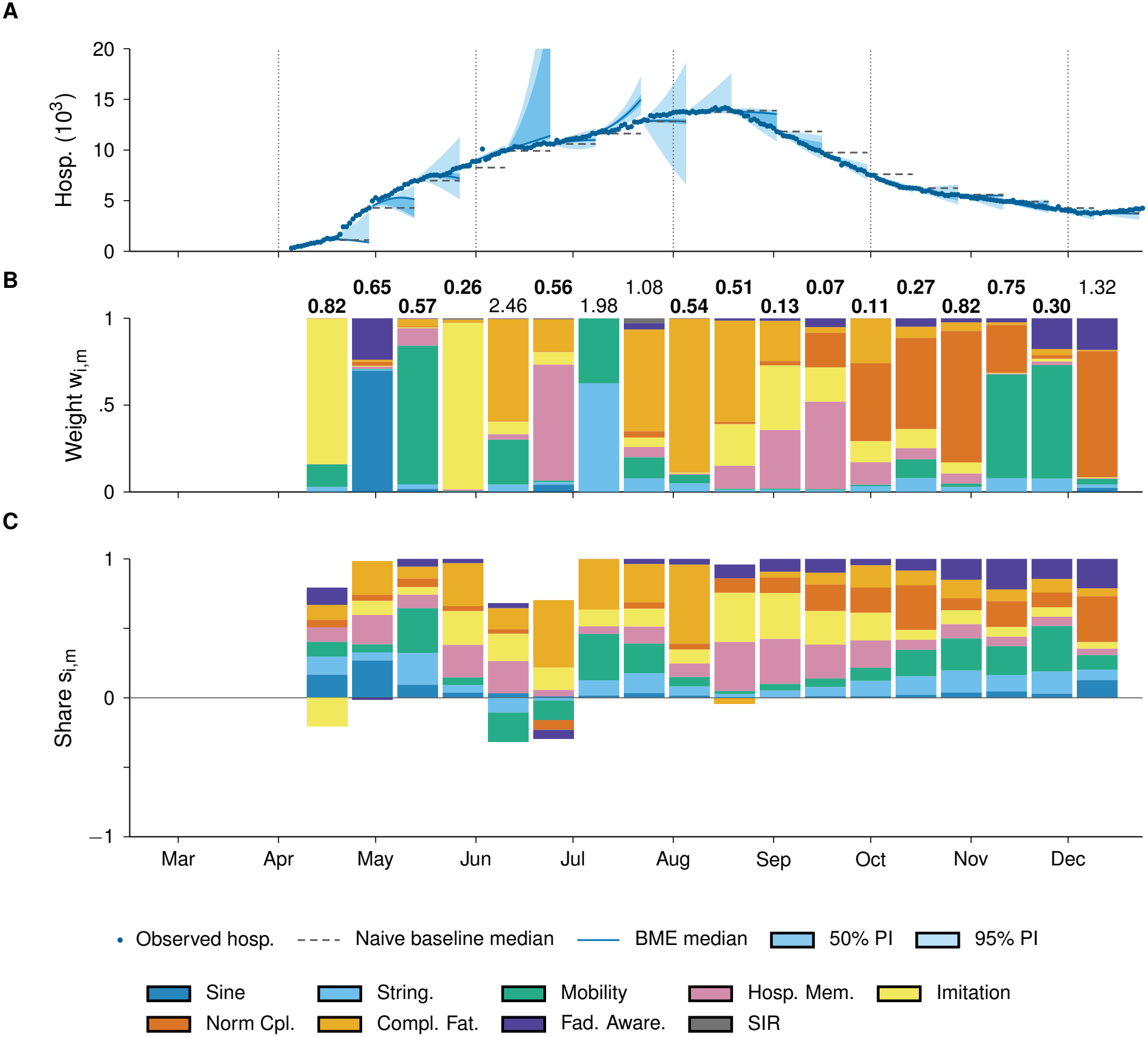
Rolling-origin forecast of Peru. (A) 14-day forecasts at rolling origins: BME median with 50% and 95% PIs, observed hospital occupancy (dots), and naive baseline median (dashed). (B) Learned weights ***w***_i_ at each origin. Above each bar is that origin’s rWIS, bold where it is below one. (C) Shapley share *s*_i,m_ of each behavioural member at each origin.

**Table 2.**
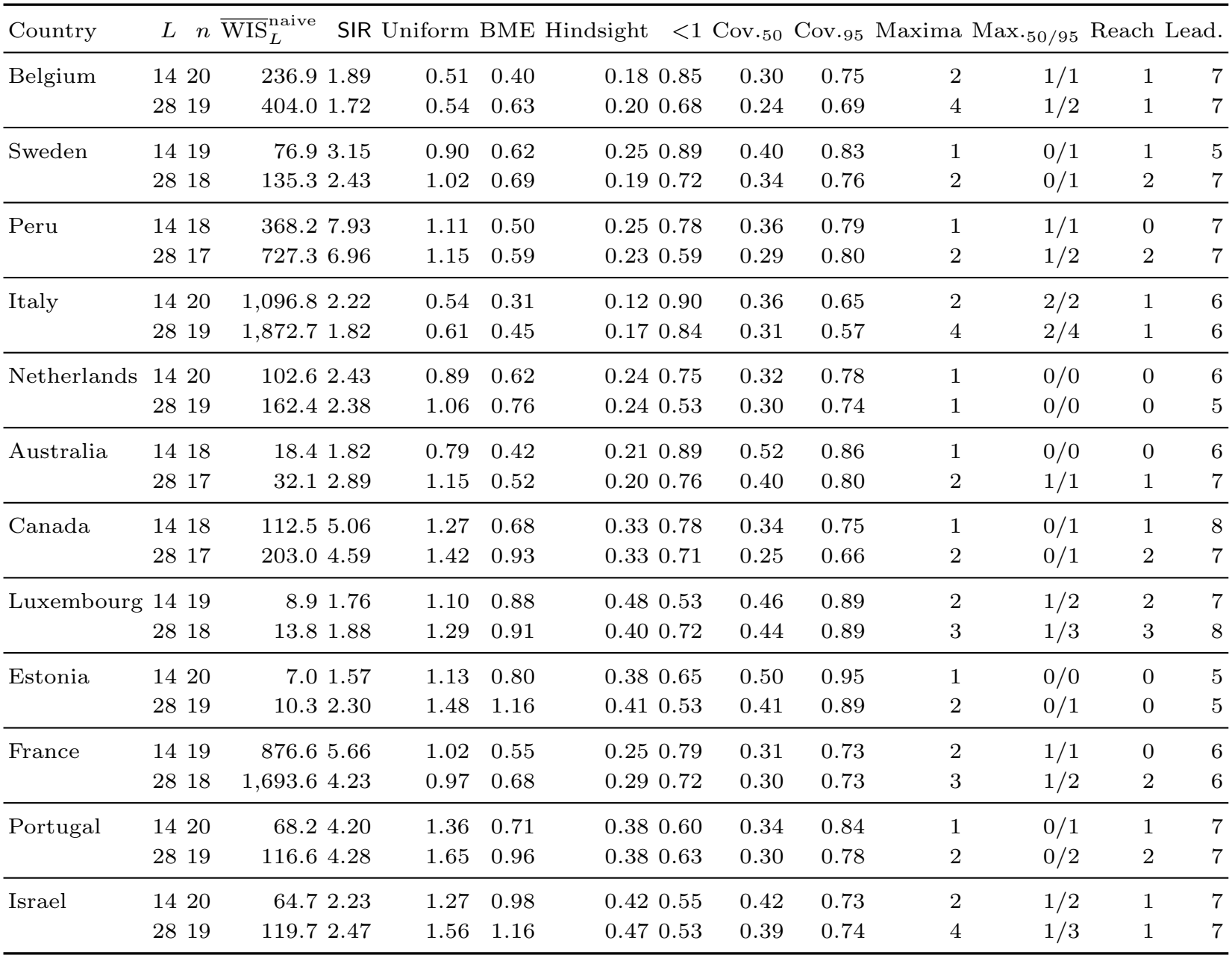
Forecast skill by country. Forecast skill per country and horizon *L* (days) over *n* rolling origins. 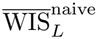is the geometric-mean WIS of the naive baseline; the next four columns are 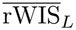 relative to it for the SIR model alone (SIR), the uniform combination, the BME forecast and the combination under hindsight weights. *<*1 is the fraction of origins with rWIS of the BME below one; Cov._50_ and Cov._95_ the coverage of its 50% and 95% prediction intervals. Maxima counts pairs of an epidemic maximum and a score window containing it; Max._50/95_ how often the 50% and 95% prediction intervals capture the maximum, Reach how often the median reaches its maximum within the window. Lead. is the number of distinct leaders 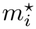, out of 8 behavioural members.

In Sweden, the rWIS is below one at 17 of the 19 origins. Around the first hospital occupancy maximum, from 2 April to 28 May, the member with the largest weight changes at each of the 4 steps between the five origins, whereas Compliance Fatigue is the leader 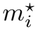 at 4 of these origins. The Shapley shares thus single out one member where the weights alternate between several (Fig 4B,C). Only at the 11 and 25 June origins, during the decreasing phase, is the rWIS of the anchored SIR model alone lower than that of the BME. Occupancy falls faster than the BME forecasts. The rWIS is above one at the last two origins, 26 November and 10 December, during the increase towards the second epidemic maximum. Because the increase has slowed at both, the median ends 1.4 and 1.3 times as high as observed.

In Peru, the rWIS of the BME is below one at 14 of the 18 origins. During the increasing phase from 16 April to 23 July, the rWIS is above one at 3 of the 8 origins, all of them between 11 June and 23 July, when the increase slows. Around the maximum occupancy, from 23 July to 20 August, Compliance Fatigue has the largest weight at all 3 origins and the largest Shapley share at 2 of them. In the decreasing phase of hospital occupancy that follows, from 20 August to 26 November, the rWIS of the BME is between 0.07 and 0.82 at all eight origins. The rWIS is above one again at the last origin, 10 December (1.32), when occupancy starts to increase. The BME has a lower rWIS than the anchored SIR model at all 18 origins (Table 2).

An rWIS of the BME above one occurs mainly when the trend in hospital occupancy changes. Examples are Belgium’s second epidemic maximum, the increase in Sweden from 26 November and the decelerating increase in Peru. The leader 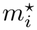 changes over time within each of these three countries, with 5 to 7 distinct leaders at *L* = 14 (Table 2), so the mechanism with the largest share depends on the origin. The member with the largest weight has a negative Shapley share at 7 of 19 origins in Belgium and 7 of 18 in Sweden, against 2 of 18 in Peru. Because the largest weight does not always show which member improves the forecast, the next subsections attribute forecast skill with Shapley values.

### Forecast skill, epidemic maxima and attribution across countries

With the same clinical parameters and priors in every country, the rWIS is below one in 22 of the 24 combinations of country and horizon (Table 2). The rWIS is below one at *L* = 14 in every country and at *L* = 28 in every country except Estonia and Israel. In every country and at both horizons except Belgium at *L* = 28, scale-anchored WIS stacking has a lower rWIS than the uniform combination ***w***^unif^ of the same anchored BME members. The anchored SIR model alone has an rWIS above one in every country and at both horizons (1.57–7.93). The forecast skill of the BME relative to the naive baseline is therefore attributable to the shape of the behavioural members’ forecasts.

From the first origin on, the median absolute daily change in hospital occupancy is 0.9% in Sweden, 1.3% in Peru and 4.1% in Belgium. At *L* = 14, the rWIS of the BME decreases in the same order. Where occupancy changes slowly, the naive baseline, i.e. the last observation, is an accurate 14-day forecast. The 95% prediction intervals are too narrow in all countries at both horizons, except in Estonia at *L* = 14.

The median of the BME reaches a maximum in about half of the score windows that contain an epidemic maximum, and it tends to overestimate that maximum hospital occupancy. The median reaches its maximum before the end of the score window in 8 of the 17 pairs of an epidemic maximum and a score window containing it at *L* = 14, and in 17 of 31 at *L* = 28. At *L* = 14, the 50% prediction interval contains the observed hospital occupancy maximum in 7 of the 17 pairs, and lies above it in 7 of the other 10. The 95% prediction interval contains the observed epidemic maximum in 12 of the 17 pairs.

The hindsight ratio Γ_i_ *≥* 1 divides the WIS under the learned weights by that under hindsight weights 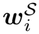. Its geometric mean over the origins of a country, 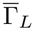, is 1.8–2.6 at *L* = 14 and 2.3–3.7 at *L* = 28 across all considered countries (Table 2). The ratio is largest where the BME itself is least skilful (Fig 6A). In Belgium, Sweden and Peru, the origin with the largest Γ_i_ has an rWIS of the BME close to or above one. At the final origin, 10 December, even hindsight weights give an rWIS above one in Sweden (1.09) and Peru (1.11), the only such origins in these countries.

**Fig 6.**
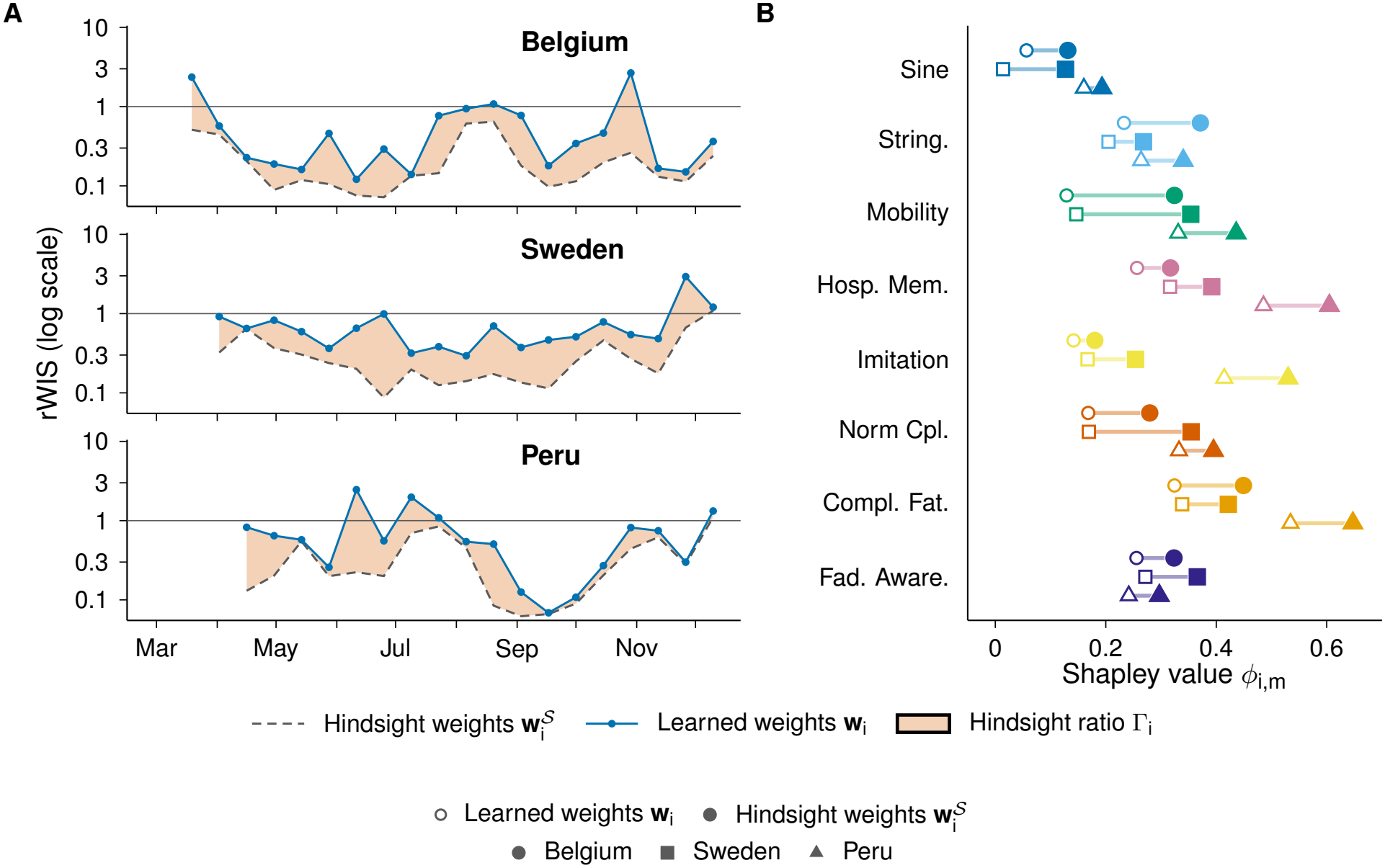
Hindsight ratio and Shapley values. (A) Per origin, the rWIS of the BME under hindsight weights (dashed) and under the learned weights of scale-anchored WIS stacking (solid), on a logarithmic scale. The height of the shaded area is the hindsight ratio Γ_i_ (Eq (26)) on that scale. (B) Per behavioural member, the Shapley value 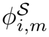 under hindsight weights (filled) against *ϕ*_i,m_ under the learned weights of scale-anchored WIS stacking (open), averaged over origins. Colour is the member and shape the country.

At *L* = 14 and under learned weights, every behavioural member has a positive mean Shapley value *ϕ*_i,m_ in all three countries, the smallest being Sine in Sweden (0.01, Fig 6B). For every member and country, the mean *ϕ*_i,m_ is below the mean 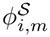 under hindsight weights. Averaged over the *exogenous* and *endogenous* members and these three countries, the mean Shapley value under learned weights is 0.71 (sd 0.14) of that under hindsight weights. Together, the behavioural members lower the WIS of the anchored SIR model by a factor of 4.8 in Belgium, 5.1 in Sweden and 15.9 in Peru. Seven of the eight behavioural members have a higher mean Shapley value in Peru than in Belgium or Sweden, Fading Compartmental Awareness being the exception. Averaged over the three countries, the mean Shapley value under learned weights is 0.29 for the *endogenous* members, 0.22 for the *exogenous* members and 0.08 for the *phenomenological* member.

### Shapley shares per epidemic phase

We attribute the forecast skill of the BME to its behavioural members with the mean Shapley share per epidemic phase, over all origins and the twelve countries (Fig 7). An origin is in the maximum phase if its score window contains an epidemic maximum, and otherwise in the increasing, decreasing or stable phase according to the change in occupancy over that window (S1 Appendix). Under hindsight weights and averaged per member, the *endogenous* members have a mean share about 0.01 larger than the *exogenous* members in the maximum and decreasing phases, and a slightly smaller one in the stable phase. The member with the largest mean share is Mobility in the increasing phase, Compliance Fatigue in the maximum and stable phases, and Fading Imitation in the decreasing phase. In the increasing phase, the two *exogenous* members have the two largest mean shares. The largest mean share in any phase is 0.20.

**Fig 7.**
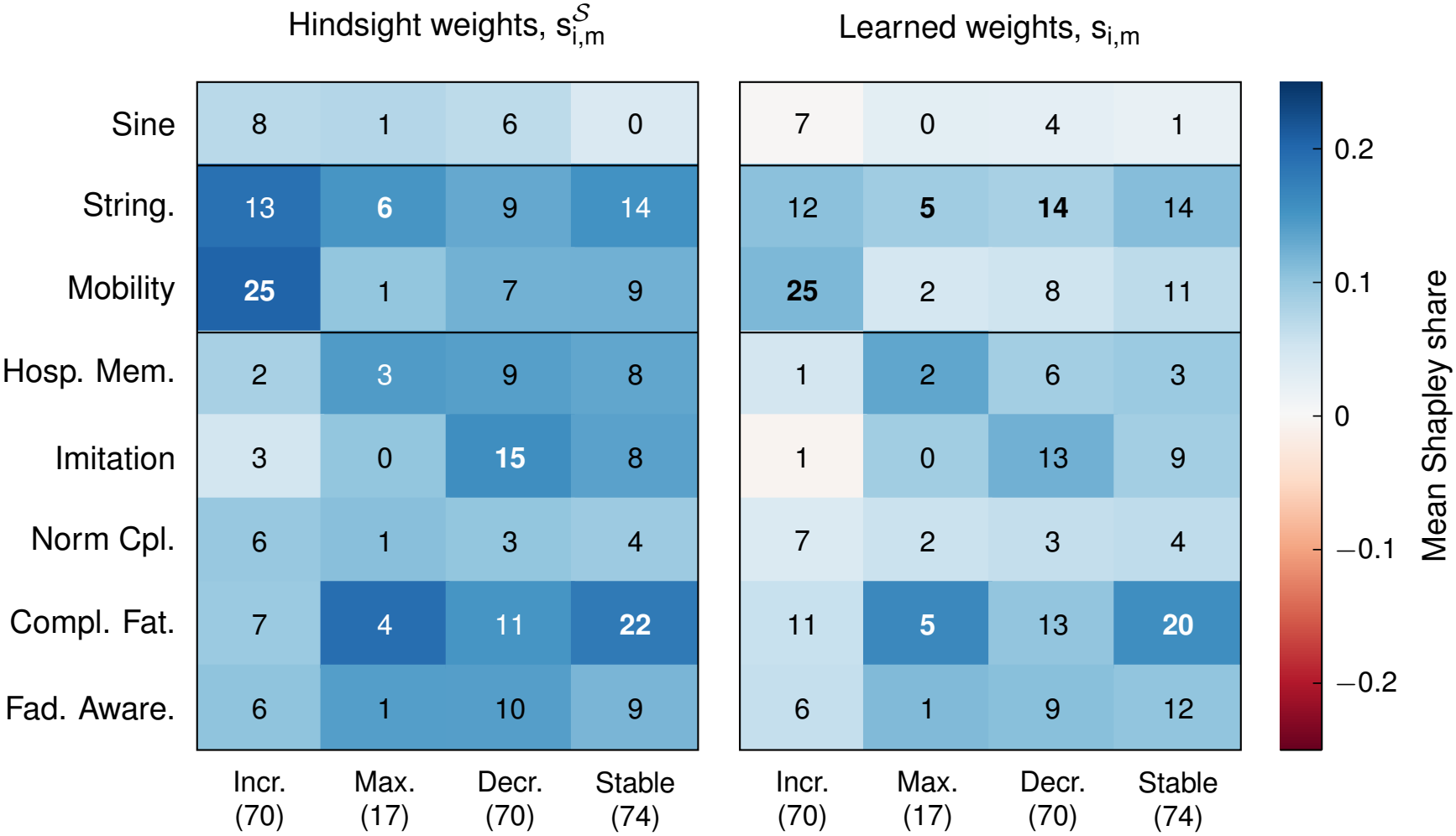
Shapley shares per epidemic phase. Mean Shapley share of each behavioural member (Eq (30)) per epidemic phase, over all origins and the twelve countries, under hindsight weights (left) and learned weights (right). The number of origins per phase is given under each column. The numbers represent the number of origins at which the member is the leader, in bold for the most frequent leader of the phase. Lines separate the *phenomenological, exogenous* and *endogenous* members.

At *L* = 28, the same members have the largest mean share in the increasing, maximum and decreasing phases, and Stringency has it in the stable phase, slightly above Compliance Fatigue (0.18 against 0.17; Fig B in S2 Appendix). The mean share and the number of origins at which a member is the leader 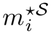 can rank members differently. At the maximum at *L* = 14, Stringency is the leader at the most origins (6 of 17), but Compliance Fatigue (4) has the largest mean share.

At *L* = 14, the member with the largest mean share in each phase is the same under learned as under hindsight weights. Mean shares are negative only under learned weights, for Sine and Fading Imitation in the increasing phase. Hindsight weights can set the weight 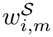 of a member that does not improve the forecast to zero, so its hindsight Shapley value 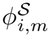 cannot be negative.

## Discussion

An ensemble of a compartmental SIR model and eight extensions of it with dynamic behavioural responses was used to forecast hospital occupancy in twelve countries that differ in size, population density and governmental interventions in the 2020 COVID-19 pandemic [13]. The nine members of the Behavioural Model Ensemble (BME) shared the same SIR transmission structure and clinical parameters, and differed only in their behavioural response, which we classified as either being *phenomenological*, relying on *exogenous* data, or using *endogenous* model states. Applying the BME to a novel outbreak requires only its data on population and hospital occupancy and, for the *exogenous* behavioural members, on mobility or stringency, without having to respecify models or parameters.

Although comparisons are indicative only because target, forecast horizon and country differ, the forecast skill of the BME is of the same order as that of the multi-team forecast hubs [37, 38]. Relative to a naive baseline of the same kind, the median ensemble of the European COVID-19 Forecast Hub reached an rWIS of 0.71 and its typical member 1.04 [38]. Because hospital occupancy changes slowly, the naive baseline is more accurate and the rWIS values are not comparable with those for incidence.

The forecast skill of the BME depends on the addition of behavioural mechanisms and anchoring, because the anchored SIR model alone does not improve skill on the naive baseline in any country. Dynamically learned weights improve on uniform weights in all but one combination of country and horizon (Belgium at *L* = 28), whereas they have rarely done so for forecast hubs and nowcast ensembles [41, 42] and only marginally for a combination of three behavioural models [8]. Because the members of a forecast hub are built independently, each to forecast well in every phase of the epidemic, their optimal weights are expected to stay close to uniform. In contrast, the members of the BME share their transmission model and clinical parameters, so a member whose behavioural mechanism does not describe the current phase well forecasts poorly, and the optimal weights can concentrate on the members whose mechanism does. This common transmission model reduces the diversity in forecasts from which hub ensembles derive their robustness [44]. The BME can serve as one member of a broader forecast hub, whose other members add the diversity that the BME lacks.

The ensemble members differ only in their behavioural mechanism. The Shapley shares under hindsight weights therefore indicate which behavioural response describes the observed hospital occupancy in each epidemic phase. The largest mean share in any phase is about a fifth of the attributed improvement, so no single mechanism accounts solely for the improvement in any phase. Also, the similar shares can mean that the data do not distinguish the behavioural mechanisms.

In the increasing phase of the pandemic, the *exogenous* members, especially Mobility, have the largest mean shares. Their reduction in transmission is driven by an external signal that is concurrent with behavioural changes or governmental interventions. We expect the value of an exogenous signal to increase the more it leads the modelled outcome. In contrast, the *endogenous* members respond to the hospital occupancy, which is delayed, so their reduction starts only once the occupancy is substantial. At the maximum, Compliance Fatigue has the largest mean share, followed by Stringency, which is the leader at the most origins.

An interesting exception is Sweden, which relied on voluntary recommendations rather than on governmental interventions for most of 2020 [49, 53]. The Swedish stringency index remained low and changed little in 2020 [13], and Stringency has one of the lowest mean weights in Sweden. At the second increase in hospital occupancy in Sweden, in October 2020, Norm Compliance has the largest Shapley value. Norm Compliance leaves transmission unchanged until the hospital occupancy reaches a threshold, and then reduces it abruptly.

Shapley shares are most evenly distributed across the members during the decreasing phase of an epidemic, implying no mechanism is dominant, which is most likely a consequence of this phase being the easiest to forecast. In the stable phase, Compliance Fatigue has the largest mean share. Compliance Fatigue takes fatigue into account that accumulates under a sustained reduction, and inhibits that reduction. This effect allows for a changing behavioural response under constant hospital occupancy. Such a weakening of behavioural response is consistent with the diminishing adherence to distancing observed in 2020 [27].

A large Shapley value indicates that the corresponding mechanism describes the data, not that it generates them. Additionally, errors that act on transmission, such as an error in the generation interval, could be compensated by the behavioural reduction *f*_m_, so the Shapley value of an ensemble member also includes its ability to absorb errors. The members are low-dimensional, with parameters that are constant over the training window and the same for the whole population of a country, so they cannot be expected to capture the behaviour of a population reliably. Models designed for one country, with detailed contact, mobility and hospital structure, are better suited to identify the mechanisms of an epidemic [48, 49]. The BME can nevertheless be used to explore which behavioural mechanisms such a detailed model could include.

Learned weights are not optimal for the score window, as hindsight weights 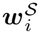 give the same ensemble members a WIS lower by a hindsight ratio of about 2 to 4 across countries and horizons. Learned weights assume that the phase of the weight window persists into the score window, which fails when the trend changes, as the members extrapolate the behaviour best suited to the phase that is ending. The hindsight ratio is higher at *L* = 28 than at *L* = 14 in every country, since a longer score window leaves more days on which the trend can change. Near a maximum in hospital occupancy, or an inflection point, the trajectory of a compartmental model is sensitive to its parameter values and forecasts are informative only a short time ahead [54]. Because the members are fitted on data that end *W* days before the origin, their forecast spans *W* + *L* days, which adds to this sensitivity. Forecast hubs, ensembles included, also rarely anticipated changes in epidemic trend for COVID-19 [38–40].

An important limitation of the BME is that its prediction intervals are too narrow. A likely cause is the tendency of scale-anchored WIS stacking to concentrate weights on a single ensemble member. Another one is that the low-dimensional members are misspecified, and under misspecification, credible intervals can be too narrow [52]. Quantile-specific weights and post-processing, such as multiplication by a geometric random walk, could widen the prediction intervals [42]. Moreover, the forecasts are retrospective and use the final, revised data, not the data available at each origin. In addition, the design choices, such as the values of the clinical parameters, the priors, the roster of members and the window lengths, were made with knowledge of how the pandemic unfolded and of the COVID-19 modelling literature, and therefore the forecast skill reported here is bound to overstate that of a real-time forecast.

The BME is a flexible forecasting methodology that can identify suitable behavioural mechanisms for an epidemic phase in multiple countries. Under hindsight weights, behavioural mechanisms based on exogenous data such as mobility patterns have the largest Shapley shares during the increasing phase, while compliance fatigue has the largest share during stable phases.

## Materials and methods

The Behavioural Model Ensemble (BME) consists of nine members: the compartmental SIR model without behavioural changes and eight behavioural extensions of it. Every member is fitted on the data before a forecast origin, and the fitted members are combined into one forecast, with weights that minimise a forecast score on held-out days. The weighted interval score (WIS) tests and compares the forecast skill of the combined forecasts, and Shapley values attribute the improvement over the SIR model to the members.

### SIR model

The BME has nine members *m* ∈ *ℳ*_0_ = {0} ∪ *ℳ*. Member 0 is the SIR model, and *ℳ* = {1, …, *M*} indexes the behavioural members of Table 1. Every member is the SIR model with a prehospital and a hospitalised compartment (Fig 8). Its ordinary differential equation (ODE) system has compartments of susceptible (*S*), infectious (*I*), prehospital (*P*), hospitalised (*H*) and recovered (*R*) people, and a population of size *N* = *S* + *I* + *P* + *H* + *R*. The prehospital compartment represents people between the infectious period and hospital admission [55]. The population proportion of compartment *X* is *ρ*_X_ = *X/N*. The members differ in their force of infection *λ*_m_, the rate at which a susceptible individual becomes infectious,

**Fig 8.**
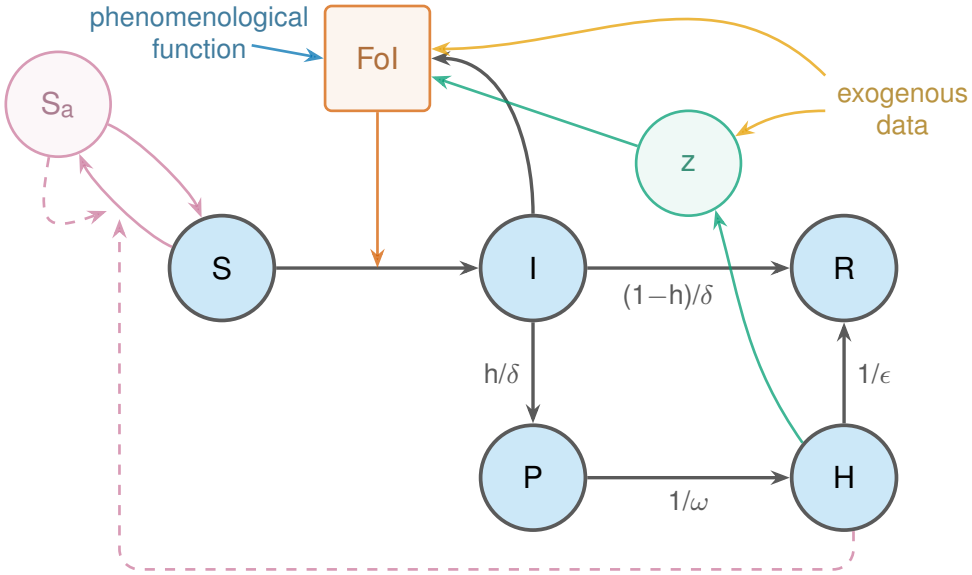
Ensemble members schematic. Schematic of the compartmental SIR model and its behavioural extensions, which take the form of *phenomenological* curves (blue), *exogenous* data (yellow), or an *endogenous* behaviour state *z* (green) and susceptible-depleting awareness state *S*_a_ (purple).

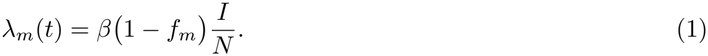

The behavioural reduction 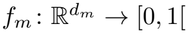 is the fraction of transmission that member *m* removes. Its *d*_m_ arguments differ between members, and are taken from time, behaviour states and member-specific parameters. The SIR model has no reduction, *f*_0_ ≡ 0. The remaining transitions are linear,

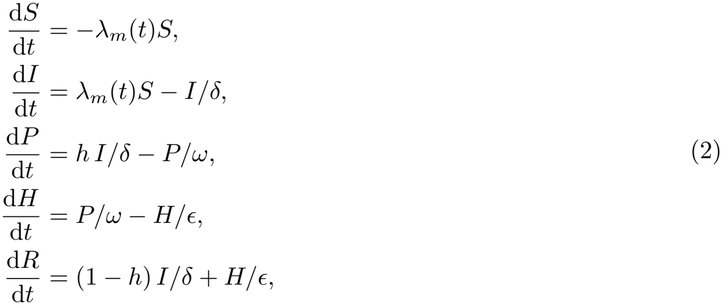

with infectious time *δ* (mean generation interval), hospitalised fraction *h*, prehospital time *ω* and hospitalisation time *ϵ*, all in days. The fraction *h* of the infectious outflow passes through the prehospital compartment *P*, which does not transmit, for a mean time *ω* before admission. Immunity is lasting, so no individual returns from *R* to *S*. The basic reproduction number is *R*_0_ = *β δ*. The hospitalised compartment *H*(*t*) is the observable of every member, and every member is fitted to the observed hospital occupancy *H*^obs^(*t*) of the same day.

Time *t* is counted in days from 1 January 2020 in every country. At the start *t*_0_ of a country’s study period, *ρ*_I_(*t*_0_) = *i*_0_ and *ρ*_S_(*t*_0_) = 1 − *i*_0_. All other compartments, including the extra states of the behavioural members, start at zero. The other parameters are fixed at values identical for all members and countries (S1 Appendix).

### Behavioural members

The nine members differ only in their behavioural reduction *f*_m_ (Table 1). The eight behavioural members span three classes: one *phenomenological* member shaped only by time, two *exogenous* members driven by external data, and five *endogenous* members that respond to the hospital occupancy within the closed ODE system. The reduction of three *endogenous* members diminishes under a sustained hospital occupancy, through fatigue (Compliance Fatigue) or a fading benefit (Fading Imitation, Fading Compartmental Awareness).

The *phenomenological* class comprises only Sine, encoding a seasonal reduction with a period of one year [56],

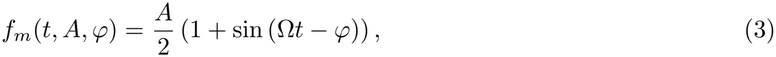

where Ω = 2*π/*365.25 radians per day. The amplitude *A* = tanh*∥*(*p, q*)*∥ <* 1 and the phase *φ* = atan2(*q, p*) of the sine are inferred through a Cartesian pair (*p, q*) to handle periodicity.

Five behavioural members use the same asymmetric memory. Their behaviour state *z* relaxes towards a target *z*_target_(*t*), with a rise time constant *τ*_*↑*_ and a decay time constant *τ*_*↓*_,

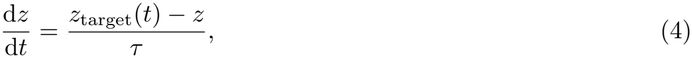

where

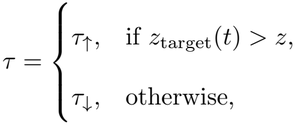

so that *z* settles at *z*_target_ under a constant target. Each of these members has a target *z*_target_(*t*) and a reduction *f*_m_.

The two *exogenous* members are driven by an external signal *u*(*t*) ∈ [0, 1]. Stringency (String.) uses the Oxford COVID-19 Government Response Tracker (OxCGRT) stringency index as *u*(*t*) to model imposed restrictions [13]. Mobility transforms the averaged relative mobility change 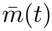 measured by Google’s COVID-19 Community Mobility Reports [57] into

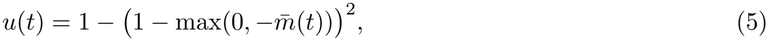

so that contacts decrease with the square of the remaining mobility 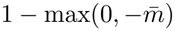 [8, 57]. Both members use Eq (4), with

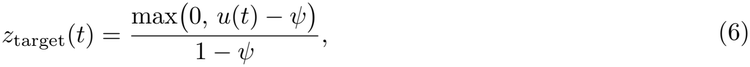

and *f*_m_(*z, A*) = *Az*, such that only a signal above the threshold *ψ* is taken into account, and *A* is the maximal behavioural reduction.

The *endogenous* members respond to the hospitalised proportion *ρ*_H_, normalised by a fixed reference proportion 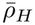 at a typical occupancy maximum (S1 Appendix). In the *endogenous* members that use Eq (4),

*τ*_*↑*_ is fixed at the same near-instantaneous value for every member and country, and *τ*_*↓*_ is inferred. Hospitalisation Memory (Hosp. Mem.) is driven by the hospital occupancy of the model itself [16, 58], i.e.,

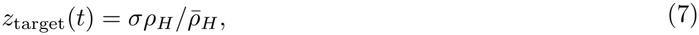

with *σ* a dimensionless driver sensitivity, *f*_m_(*z, A*) = *AG*(*z*), and the saturating map *G*(*z*) = 1 − *e*^−z^.

Norm Compliance (Norm Cpl.) has the target *z*_target_(*t*) of Eq (7), with a fixed *σ* (S1 Appendix). It uses the logistic function Λ(*z*) = (1 + *e*^−z^)^−1^ to model a threshold effect, inspired by agent-based models of observational learning [4, 59],

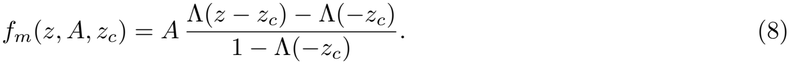

The shift by Λ(−*z*_c_) sets *f*_m_(0, *A, z*_c_) = 0, and the behavioural reduction *f*_m_ rises most steeply at the midpoint *z* = *z*_c_.

Compliance Fatigue (Compl. Fat.) extends Hospitalisation Memory, with the same target *z*_target_(*t*), by a fatigue state *x* that accumulates the adherence effort *G*(*z*) at rate *k*_F_ and recovers at rate *r*_F_ [16, 27], i.e.,

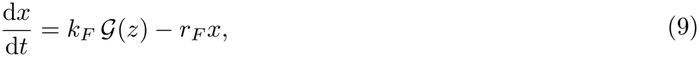

and *f*_m_(*z, x, A*) = *AG*(*z*) *e*^−x^ so that in the limit *k*_F_ → 0, we recover Hospitalisation Memory.

Fading Imitation (Imitation) models the proportion *z* ∈ [0, 1] of the population that adopts protective behaviour, with imitation dynamics [56],

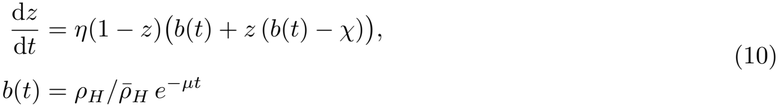

and *f*_m_(*z, A*) = *Az*. The benefit *b*(*t*) of the protective behaviour grows with hospital occupancy and fades at rate *µ*. At imitation rate *η*, the term *η*(1 − *z*) *b* seeds adoption, and the term *ηz*(1 − *z*)(*b* − *χ*) spreads it by imitation while *b*(*t*) is higher than the cost *χ*. Fig 9 compares how the reductions *f*_m_ of the four members above respond to an increase and subsequent decrease in hospital occupancy.

**Fig 9.**
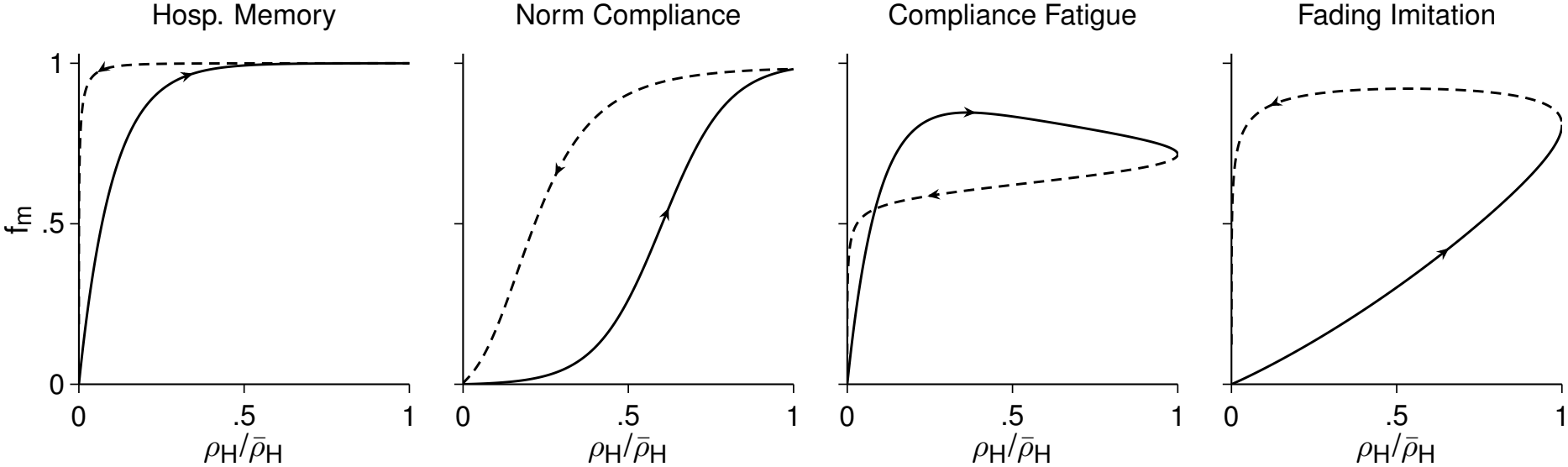
Phase trajectory of the *endogenous* behavioural responses to a Gaussian-shaped epidemic. The transmission reduction *f*_m_ of Hospitalisation Memory (*σ*= 10), Norm Compliance (*z*_c_ = 6), Compliance Fatigue (*σ*= 10, *k*_F_ = 0.005 d^−1^, *r*_F_ = 0.003 d^−1^) and Fading Imitation (*η* = 0.08 d^−1^, *χ* = 0.5, *µ* = 0.004 d^−1^) in response to a Gaussian-shaped surge in normalised hospital occupancy 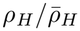 with a maximum of one. All four members have *A* = 1, and *τ*_*↓*_ = 30 days. The fixed parameters have the values in S1 Appendix, except for *k*_F_, which is five times its fixed value. The solid line is the response during the increase, the dashed line during the decrease.

Finally, Fading Compartmental Awareness (Fad. Aware.) represents an effect on the population instead of on the transmission. It has no reduction, *f*_m_ ≡ 0, and instead moves susceptible individuals into a separate aware compartment *S*_a_, in which they are infected at the reduced rate *β*(1 − *A*) [60, 61]. With 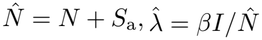 and 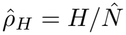, the equations for *S* and *I* in Eq (2) become

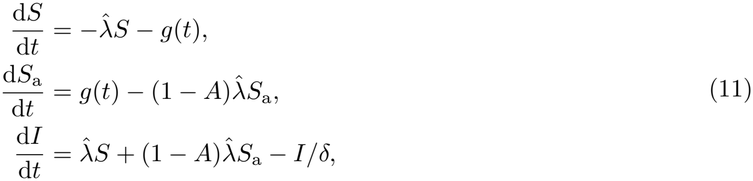

where

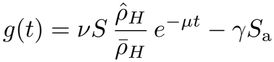

is the flow of people from the *S* into the *S*_a_ compartment, with generation rate *ν*, decay rate *γ* and a fading factor *e*^−*µt*^.

### Forecast origins and windows

The forecasts of a country are made at *n* rolling origins *T*_i_ = *T*_1_ + (*i* − 1)*D, i* = 1, …, *n* [62]. The ODEs are solved numerically from *t*_0_, and observed occupancy is available from the reporting start *t*_r_ *≥ t*_0_. Each origin *T*_i_ splits the observed days into three consecutive windows (Fig 2),

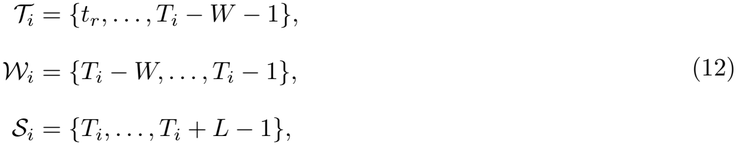

the training window, the weight window of *W* days and the score window of *L* days, where *L* is the forecast horizon. The BME members are fitted on 𝒯_i_, their learned weights are optimised on the leave-future-out window 𝒲_i_, and the combined forecast is scored on 𝒮_i_ [63, 64].

### Bayesian inference

Every member *m* listed in Table 1 is fitted independently on the training window 𝒯_i_. Its parameters *θ*_m_ are *R*_0_ and the free parameters of Table 1, with the prior *p*_0_(*θ*_m_) (S1 Appendix). A Gaussian approximation to a Poisson count likelihood compares the modelled hospital occupancy *H*_m_(*t*; *θ*_m_) of member *m* with the observed occupancy,

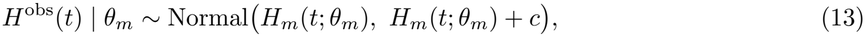

independently for every day *t* ∈ *T*_i_, with a variance floor *c*. The likelihood is tempered, and the posterior of member *m* is

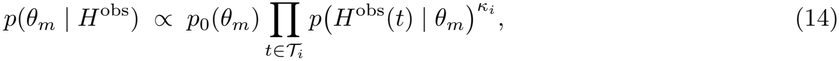

a general Bayesian update with learning rate *κ*_i_ = min{1, ESS_0_*/*|*T*_i_|} [65]. The residuals of consecutive days are autocorrelated, so the tempered likelihood counts the |*T*_i_| training days as at most a fixed effective sample size (ESS_0_) of independent observations. The same learning rate *κ*_i_ applies to every member. Sampling the posterior gives draws *θ*_mj_, which produce occupancy trajectories *H*_mj_(*t*) = *H*_m_(*t*; *θ*_mj_), *j* = 1, …, *J*. The nine members are thus fitted to the same observations and differ only in the behavioural mechanism.

### Forecast scoring

#### Weighted interval score

A forecast at day *t* is a predictive distribution 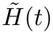 of the observed occupancy *H*^obs^(*t*). Its score over a window *X* is the mean WIS [66] over the days in the window *X*,

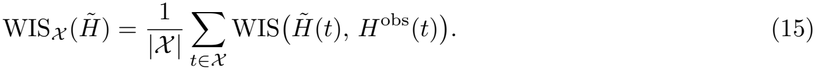

The daily WIS of a forecast 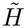 for an observation *y* combines the absolute error of its median with the interval scores of its *K* central (1 − *ϱ*_k_) prediction intervals. With *q*_p_ the *p*-quantile of 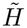,

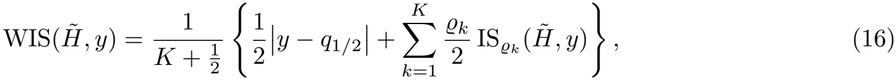

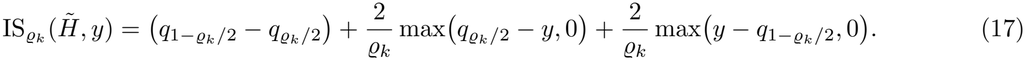

#### Naive baseline

Scores are reported relative to the naive baseline, a parameter-free random walk [37, 38]. At origin *T*_i_, the walk starts from the last observation before the score window, *H*^obs^(*T*_i_ − 1). Its increments 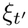 are drawn independently and uniformly from the first differences of the observed occupancy up to that day, taken with both signs,

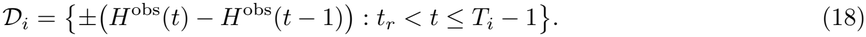

The forecast at day *t* ∈ *S*_i_ is the walk, floored at zero,

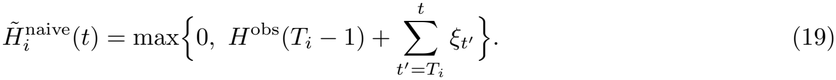

As *D*_i_ is symmetric, the median forecast is the last observation *H*^obs^(*T*_i_ − 1). The relative weighted interval score (rWIS) of a forecast 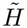 at origin *T*_i_ is the ratio of its score to that of the naive baseline on the same score window,

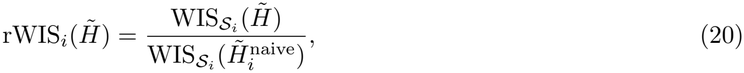

so that a value below one means a higher forecast skill than the naive baseline.

### Forecast stacking

#### Combination of the ensemble members

A weight vector 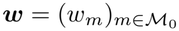 in the simplex Δ = {***w*** ∈ ℝ^M+1^: *w*_m_ *≥* 0, *∑* _m_ *w*_m_ = 1} combines the members on a window *X* into the combination with weights ***w***, the predictive distribution

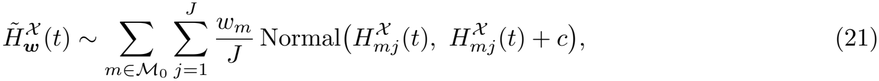

with *t* ∈ *X*, in which every posterior draw of member *m* has weight *w*_m_*/J* and the observation noise of Eq (13). The same combination without observation noise is 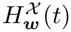. The draws are the posterior trajectories *H*_mj_, anchored to the observation on the day before the window, *t*_*X*_ = min *X* − 1,

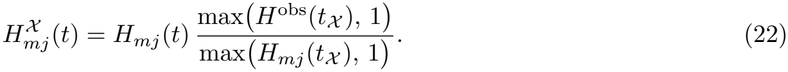

Anchoring is a multiplicative intercept correction [67, 68], applied to every member before combining, as in the post-processing of nowcast ensembles [42]. The anchor day is the last training day for *W*_i_, and the last weight day for *S*_i_.

#### Member stacking

For a set of behavioural members *C* ⊆ *ℳ*, the weights in Δ(*C*) = {***w*** ∈ Δ: *w*_m_ = 0 for *m* ∉ *C* ∪ {0}} combine only the members of *C* and the SIR model. The stacking procedure on a window *X* minimises the WIS of the combination without observation noise on that window,

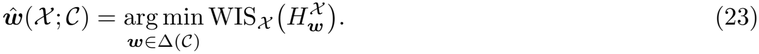

With all members, ***ŵ*** (*X*) = ***ŵ*** (*X*; *M*). Four weight vectors are considered,

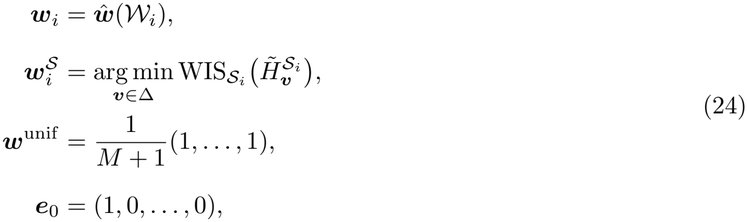

where ***e***_m_ is the unit vector that puts all weight on member *m*. The learned weights ***w***_i_ are those of scale-anchored WIS stacking. Applied on the score window, they give the combined forecast 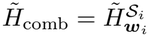. The hindsight weights 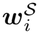 are optimised on the score window itself. Quantities derived from hindsight weights are marked with the superscript *S*, and those derived from learned weights with the superscript *W*, which is omitted unless a formula covers both. Two comparators are the uniform weights ***w***^unif^ and the SIR model alone, ***e***_0_.

#### In-sample combination

For the in-sample check, every BME member is fitted once as explained above, but on all observed days *P* = {*t*_r_, …, *t*_end_} instead of *T*_i_, and the unanchored draws *H*_mj_ of the behavioural members *m* ∈ *ℳ* are combined over *P*, without the SIR model. The weights are uniform, 1*/M*, or those of in-sample WIS stacking, which minimise the WIS of that combination without observation noise.

### Forecast skill analysis

#### Forecast measures

At origin *T*_i_ with horizon *L*, the combined forecast has the score 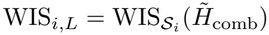 and the relative score 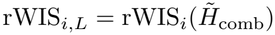. Its coverage is the fraction of days *t* ∈ *S*_i_ on which *H*^obs^(*t*) lies inside the 50% or 95% prediction interval of 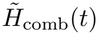. Over the *n* origins of a country, scores are aggregated as

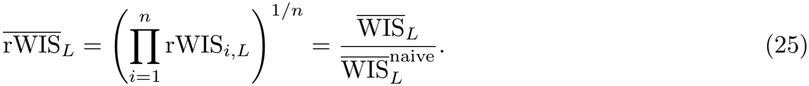

The comparators ***w***^unif^ and ***e***_0_ are scored in the same way, on the same score windows and from the same anchored draws.

#### Hindsight ratio

Under hindsight weights, the BME members score 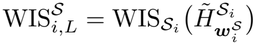 on the same score window. The hindsight ratio of origin *i* is the ratio by which the learned weights score worse,

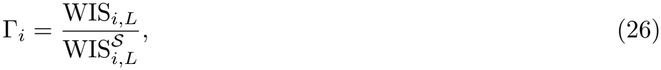

and its geometric mean over origins, 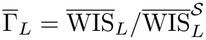, is the hindsight ratio of a country.

#### Shapley attribution

Shapley values attribute the improvement of the BME over the SIR model alone to the individual behavioural members [47, 69]. A subset *C* ⊆ *ℳ* of behavioural members is scored on the score window with its learned weights 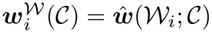 or with its hindsight weights 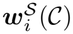, which are obtained as 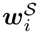 in Eq (24) with the members restricted to *C* ∪ {0},

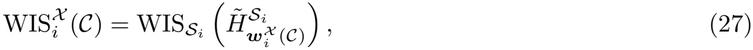

for *X* ∈ {*W, S*}. The full set *C* = *ℳ* gives 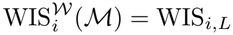 and 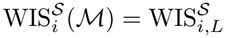, and the empty set *C* = *∅* gives the SIR model alone. The improvement of *C* is its log-improvement over the SIR model alone,

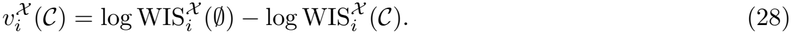

The Shapley value of member *m* ∈ *ℳ* is its marginal improvement 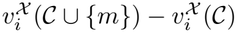, averaged over the *M* ! orders in which the behavioural members can be added,

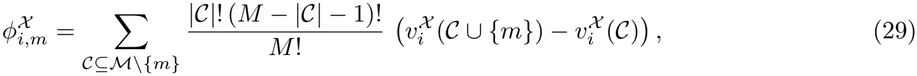

with *ϕ*_i,m_ for learned and 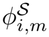 for hindsight weights. The Shapley share of member *m* normalises its Shapley value by the total absolute attribution of all members,

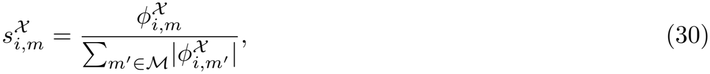

with *s*_i,m_ for learned and 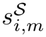 for hindsight weights. A Shapley share is negative for a member whose addition decreases the forecast skill of the combined forecast on average, and the absolute Shapley shares sum to one. The leader of origin *i* is the behavioural member with the largest Shapley share, 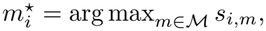 or 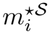 under hindsight weights.

### Experimental protocol

#### Data for the countries considered

We use national COVID-19 hospital occupancy, the number of patients in hospital on a given day, for twelve countries [70, 71]. The hospital occupancy data, the stringency index [13] and the Google mobility data [57] were accessed on 27 January 2026. All three sources are aggregated at national level, and the authors had no access to information that could identify individuals. The only country-specific inputs are the constant population, the hospital occupancy series and the signals *u*(*t*). The reporting start *t*_r_ is the first day on which occupancy reaches 1 per 100,000 inhabitants. If a country reaches this threshold after 13 March 2020 but already has a positive occupancy on that day, *t*_r_ is 13 March. This date is the last training day of the earliest forecast origin, 19 March. The study period starts at *t*_0_, which precedes *t*_r_ by the number of days that the predicted hospital occupancy of the SIR model with *R*_0_ = 2.5 takes to grow from the initial condition to the occupancy observed on *t*_r_.

A signal is used up to the last training day *T*_i_ − *W* − 1 in a fit, and up to *T*_i_ − 1 in the trajectories over the weight and score windows. After that day it is held at its last value, the status quo assumption of [8], so no forecast uses a signal observed on or after its origin.

#### Fitting and forecasting

The clinical parameters of the SIR model, the priors of the free parameters and the sampler settings are identical in every country. The observation noise floor is *c* = 10. The likelihood is tempered with ESS_0_ = 10 days. Consecutive forecast origins are *D* = 14 days apart. The weight window is *W* = 5 days long, and the horizons are *L* ∈ {14, 28} days.

## Data and code availability

All code and the result data underlying the findings of this study are available on Zenodo (https://doi.org/10.5281/zenodo.24714861) [72]. The input data are publicly available: hospital occupancy and population from the COVID-19 Data Hub (https://covid19datahub.io) [70, 71], the stringency index from the Oxford COVID-19 Government Response Tracker (https://github.com/OxCGRT/covid-policy-dataset) [13], and mobility data from Google’s COVID-19 Community Mobility Reports (https://www.google.com/covid19/mobility/) [57]. The Zenodo archive includes a script and instructions to build the input files from these sources. S3 Appendix reports this work against the EPIFORGE guideline for epidemic forecasting research [73].

## Use of generative AI

T.V.W. used Anthropic’s Claude Sonnet and Opus models (versions 4.8 to 5.5), mainly through Claude Code, to assist with writing code, exploratory analyses, producing figures and reviewing the text. T.V.W. verified and reviewed all generative A.I. output and takes responsibility for its use in the manuscript.

## Supporting information

**S1 Appendix. Experimental set-up**.

**S2 Appendix. Rolling-origin forecasts for the remaining countries**.

**S3 Appendix. EPIFORGE reporting checklist**.

